# Using deep learning and image translation to ferret out glomerular pathology in Ebola virus disease

**DOI:** 10.64898/2026.12.04.771315

**Authors:** Syed Qasim Gilani, Michael Murphy, John G. Bernbaum, Yanling Liu, David X. Liu, Daniel B. Woodburn, Jeremy Bearss, Venkatesh Mani, Jeffrey Solomon, Ian Crozier, C. Paul Morris

## Abstract

Acute tubular injury is well described in animal models of Ebola virus disease (EVD) but glomerular pathology has received less attention and is poorly characterized. In a lethal ferret model of EVD, we used deep learning (DL) interpretability techniques to systematically localize subtle glomerular injury patterns in periodic acid–Schiff (PAS)–stained kidney sections from Ebola virus (EBOV)-exposed ferrets at terminal disease and from unexposed controls. We trained classification models to differentiate glomeruli from EBOV-exposed vs. unexposed ferrets using extracted glomerular regions and applied custom high-resolution tiled class activation mapping (CAM) to localize discriminative micro-regions at cellular scale. To further investigate class-defining differences, we trained a cycle-consistent generative adversarial network (CycleGAN) to transform images of EBOV-exposed glomeruli toward an unexposed appearance in order to localize transformation differences. Across methods, injury patterns localized to specific glomerular compartments, consistent with endothelial injury, capillary-loop alterations, nuclear changes, and mesangial injury. Ultrastructural evaluation corroborated widespread endothelial damage with loss of fenestration and detachment, intraluminal material (fibrin and virus), podocyte injury with focal foot process effacement, and mesangial degeneration that included viral structures. Via DL methods and generative transformation, we identify previously unrecognized glomerular injury that was confirmed by electron micrography in a lethal ferret model of EVD.

## Introduction

Ebola virus disease (EVD), caused by Ebola virus (EBOV) infection, is associated with high case fatality rates (CFR). Patients with severe EVD can develop multi-organ dysfunction syndrome (MODS). Renal dysfunction, including acute kidney injury (AKI) is strongly associated with mortality in EVD[1–3], with the association between baseline serum creatinine and mortality persisting after adjustment for viral load and treatment assignment[3]. The mechanisms underlying AKI in human EVD remain incompletely defined, and human renal histopathologic data are limited [1 2 4 5]. Renal injury is presumed secondary to acute tubular injury of multifactorial origin, including EVD-associated hypovolemia, viral sepsis, and/or myoglobin injury related to rhabdomyolysis[6]. In lethal animal models of EVD, histopathologic abnormalities are identified in the kidney at terminal disease. The pattern of kidney injury varies among animal models, but acute tubular injury with or without acute interstitial nephritis is a common feature [7 8]. Across the models, glomerular abnormalities have also been described, including fibrin microthrombi[9 10], endothelial injury, and podocyte damage[9], but the severity, frequency, and significance of these findings are not well-defined in the literature.

Especially in an era of nonhuman primate (NHP) scarcity, the domestic ferret (*Mustela putorius furo*) is an increasingly tractable lethal model of EVD[11 12]. In the terminal kidneys of lethally EBOV-exposed ferrets, tubulointerstitial abnormalities (tubular casts, tubular injury) and acute interstitial nephritis associated with viral antigen detection have been reported, but descriptions of glomerular pathology are limited: capillary wall thickening is reported as the primary glomerular finding. We hypothesized that comprehensive investigation of glomerular histopathology would reveal additional, previously undescribed abnormality in the ferret model of EVD.

A major challenge to the identification of subtle structural changes in tissues is that conventional histopathologic evaluation is primarily based on visual recognition of morphologic features by trained observers. Although specific features are categorized and listed on pathology reports, reported results may be influenced by the study design and objectives, feature selection bias, observer expertise, and the inherent limitations of visual assessment. Traditional pathologic training and human visual assessment target recognizable morphologic patterns, particularly discrete or conspicuous abnormalities such as necrosis, thrombus formation, or inflammatory infiltrates. However, the human visual axis (and neural interpretation) is less well suited to detecting small but consistent shifts in continuous morphologic features distributed across large numbers of cells or structures. For example, modest increases in cell size, capillary caliber, nuclear chromasia, or cell number may be biologically “abnormal” but be missed in standard histopathologic examination. Especially when subtle, these distributed and consistent quantitative differences may, however, provide sufficiently granular information for computational models to distinguish disease states.

Deep learning (DL) classifiers trained to differentiate diseased tissues from healthy tissues provide a potential means to detect subtle disease-associated morphologic patterns. In some cases, DL models can accurately distinguish disease states even when the discriminative differences are not readily apparent to human observers[13 14]. As opposed to traditional feature-based approaches, discriminative morphologic features do not need to be pre-specified by an observer; rather, these models enable identification and leverage of statistical patterns agnostically across entire “disease versus no disease” datasets. Although the development of models that can accurately classify disease states is clearly useful, unbiased approaches also provide unanticipated opportunities for discovery, hypothesis generation, and new lines of inquiry into pathogenesis. A model capable of differentiating diseased from healthy tissue would serve as the starting point for identifying morphologic changes associated with disease.

This has been partially explored with class activation mapping (CAM), an interpretability tool that highlights regions most influential in classifier decision-making [15–17]. Although CAM has been used extensively to localize discriminative image regions, specific use as a histopathologic analysis tool for discovery of previously unrecognized disease-associated features has been more limited.

Generative models provide another potential approach to discovery. Generative adversarial networks (GANs) have shown considerable promise for domain adaptation, image normalization, and data augmentation [18 19]. An additional, albeit less conventional, application of generative models is in lesion detection [18 20]. Although generative approaches have been deployed towards lesion and anomaly detection across several imaging domains, their use in discovering subtle, previously unrecognized histopathologic features remains more limited. As such, these methods may complement routine visualization of morphologic features as a strategy to distinguish disease states that are difficult to identify through conventional histopathologic assessment alone.

We hypothesized that combining DL classification with interpretability approaches could systematically identify EVD-associated pathology that might be overlooked during routine histopathologic assessment. We trained classifiers to distinguish glomeruli from the kidneys of EBOV-exposed versus unexposed ferrets, then used three complementary approaches to identify discriminatory features: (1) class activation mapping (CAM) on whole glomerular images, (2) high-resolution overlapping tiled CAM analysis to achieve cellular-level resolution, and (3) CycleGAN-based image transformation to visualize and identify features specific to EBOV-exposed animals. Features identified through this approach were then evaluated by ultrastructural analysis.

## Methods

### Ethics and Biosafety

Animal work was performed in the biosafety level 4 laboratory at the Integrated Research Facility at Fort Detrick, which is accredited by the Association for Assessment and Accreditation of Laboratory Animal Care International and was part of the NIAID division of Clinical Research at the time of the study. The division’s Animal Care and Use Committee approved the procedures, which complied with the Animal Welfare Act, Public Health Service policy, and the *Guide for the Care and Use of Laboratory Animals* (8^th^ ed.). This study used archived tissues from a previous study[8]; no additional animals were used.

### Sample selection

A previous study at our facility characterized Fe-PyC3A magnetic resonance imaging (MRI) features in lethally EBOV-exposed (variant Makona) and unexposed ferrets[8]. Samples were obtained from archived tissues collected from EBOV-exposed ferrets at terminal infection (n=5) and unexposed control ferrets (n=7)[8]. All ferrets but one underwent Fe-PyC3A MRI at three timepoints during the study; a single unexposed ferret was Fe-PyC3A MRI imaged but died during the procedure for unknown causes. EBOV-exposed and unexposed animals underwent the same imaging procedures and tissue-processing workflow. Samples from a third group of ferrets euthanized at 3 days post-infection were obtained solely for initial glomerular segmentation model training. Kidney tissue blocks were obtained from archived specimens, and new kidney slides were stained with periodic acid-Schiff (PAS). Slides were scanned at 40× magnification using an Olympus VS200 slide scanner.

### Glomerular segmentation model training and glomerular extraction

Regions of interest from each PAS-stained slide were annotated for glomeruli by a board-certified pathologist. Training data consisted of image patches extracted from renal cortex, medulla, fat, and other adjacent tissues present (e.g. adrenal gland). Image patches and corresponding segmentation masks were tiled into 25,238 images of 512 × 512 pixels.

An nnU-Net v2 model was trained for 1,000 epochs [21]. This was done with 5-fold cross validation (80% training, 20% validation split). The resulting glomerular segmentation model was applied to 12 whole-slide images from 12 animals, including 5 EBOV-exposed ferrets and 7 unexposed ferret controls. Due to memory constraints, whole-slide images were patched (10,000 x 10,000 pixels) prior to prediction with the nnU-Net model. After prediction, whole slide masks were restitched as described in [22].

Each noncontiguous area of glomerulus was labeled, and the centroid was determined using scipy.ndimage. A 1024 × 1024 pixel image (140 µm × 140 µm) centered on each centroid was then extracted. Color normalization was performed using the Macenko method using HistomicsTK[23].

### Full glomerulus image classifier training and class activation mapping

A total of 9,906 nnU-Net segmented glomerular images were used to train a classifier to differentiate EBOV exposure status (4,346 EBOV-exposed, and 5,560 unexposed). To prevent data leakage, 5-fold cross validation was performed using StratifiedKfold at the individual animal level to balance class proportions across folds. For each cross-validation fold, images from one fold were reserved as the test set, and the remaining folds were used for training and validation.

An 80/20 split (tile-level) was used for training and validation. Images were resized to 256 × 256 pixels, and extensive data augmentation was used in the training set, including random horizontal flips, color jitter, sharpness adjustment, auto-contrast, global histogram equalization (applied with 20% probability), rotation, and grayscale conversion.

EfficientNetV2-S models were trained using the Adam optimizer (learning rate = 0.0001) and cross-entropy loss, with learning rate scheduling (step decay every 7 epochs, decay rate 0.1). Training and validation loss and accuracy were recorded at each epoch, and the model achieving the highest validation accuracy was saved.

After training, the best model was evaluated on the held-out test fold, and predictions, probabilities, accuracy, and confusion matrices were reported. Class activation maps (CAMs) were generated using HiResCAM in PyTorch[24].

### Masked glomerulus image classifier training

To remove the influence of any pixels that were not from the glomeruli (e.g. tubules), any pixels that were not part of the glomeruli were masked. Masks of glomeruli were created along with the 1024 × 1024 pixel glomerulus images extracted above. Masks were used to pinpoint the location of the glomerulus in each region, and all pixels not associated with the glomerulus were changed to a white color (R,G,B = [255, 255, 255]).

A classifier was then trained on the masked glomerular images as above in the full glomerulus image classifier training section.

### Tiled glomerulus classifier training, and MOSAIC-CAM analysis

Each glomerular image was tiled into 256 × 256 pixel patches to train a patch-level classifier using the same training parameters described for the full-glomerulus classification model.

For interpretability analysis, each glomerular image was analyzed using multi-overlap spatial aggregation of interpretability CAMs (MOSAIC-CAM). Overlapping 256 × 256 pixel patches were extracted using a stride of 64 pixels and processed with a fine-tuned EfficientNetV2-S classifier. HiResCAMs were generated for the EBOV-exposed class (class 1) from the final convolutional layer. Patch-level activation maps were aggregated into a whole-image heatmap using Gaussian-weighted averaging of overlapping patch activations with a 256 × 256-pixel weighting window and a standard deviation of 64 pixels in each spatial dimension. For each 1024 × 1024-pixel image, this configuration yielded 169 overlapping patches with complete image coverage, without padding, boundary wrapping, or adjustment of the regular stride. Each resulting full-resolution CAM was independently normalized within the segmented glomerular region and overlaid onto the original image, with visualization restricted to glomerular tissue.

### CycleGAN training

Following Macenko stain normalization, glomerular images from EBOV-exposed and unexposed animals were resized to 256 × 256 pixels and converted to tensors, with RGB pixel intensities linearly scaled from [0,255] to [−1,1]. Images were organized into groups by exposure-status and loaded using a PyTorch DataLoader with batch size 1.

A CycleGAN architecture was implemented in PyTorch, consisting of ResNet-based generators with nine residual blocks and PatchGAN discriminators. Models were trained for 100 epochs using the Adam optimizer (learning rate 0.0002, β = 0.5, 0.999), minimizing adversarial, cycle-consistency, and identity losses. Model checkpoints were saved at each epoch. Representative translated images with color-coded difference maps were generated for qualitative assessment.

### Electron microscopy

Electron microscopy was performed on the kidneys from the same animals as the rest of the study. Ultra-thin sections measuring 70-80 nm in thickness were collected from previously embedded resin blocks containing kidney tissue using a Leica EM UC7 Ultramicrotome (Leica Microsystems, Deerfield, IL USA), and mounted on 150 mesh copper grids. The grids were post-stained with alkaline lead citrate and the samples were examined using a FEI Tecnai Spirit Twin transmission electron microscope, Model G2 F20 (Thermo Fisher Scientific, Waltham, MA, USA), operating at 80 kV. Digital electron micrographs were collected using an AMT Nanosprint12 Megapixel CMOS side-mounted camera (Woburn, MA, USA). Samples from all animals in this study were examined ultrastructurally. Each sample was reviewed for the presence of glomeruli.

### Data availability

The dataset supporting this study will be made publicly available upon publication of the peer-reviewed article.

## Results

### Review of PAS-stained slides by light microscopy reveals pathologic changes within the glomerular vasculature

PAS-stained glomeruli from unexposed ferrets showed a range of morphologic variation (**Figure 1**), but most exhibited open, rounded capillary loops with delicate PAS-positive walls and small endothelial nuclei (**Figure 1A-B**). Mesangial areas contained PAS-positive matrix and Bowman’s space was generally clear, although occasional glomeruli contained scant debris.

**Figure 1:**
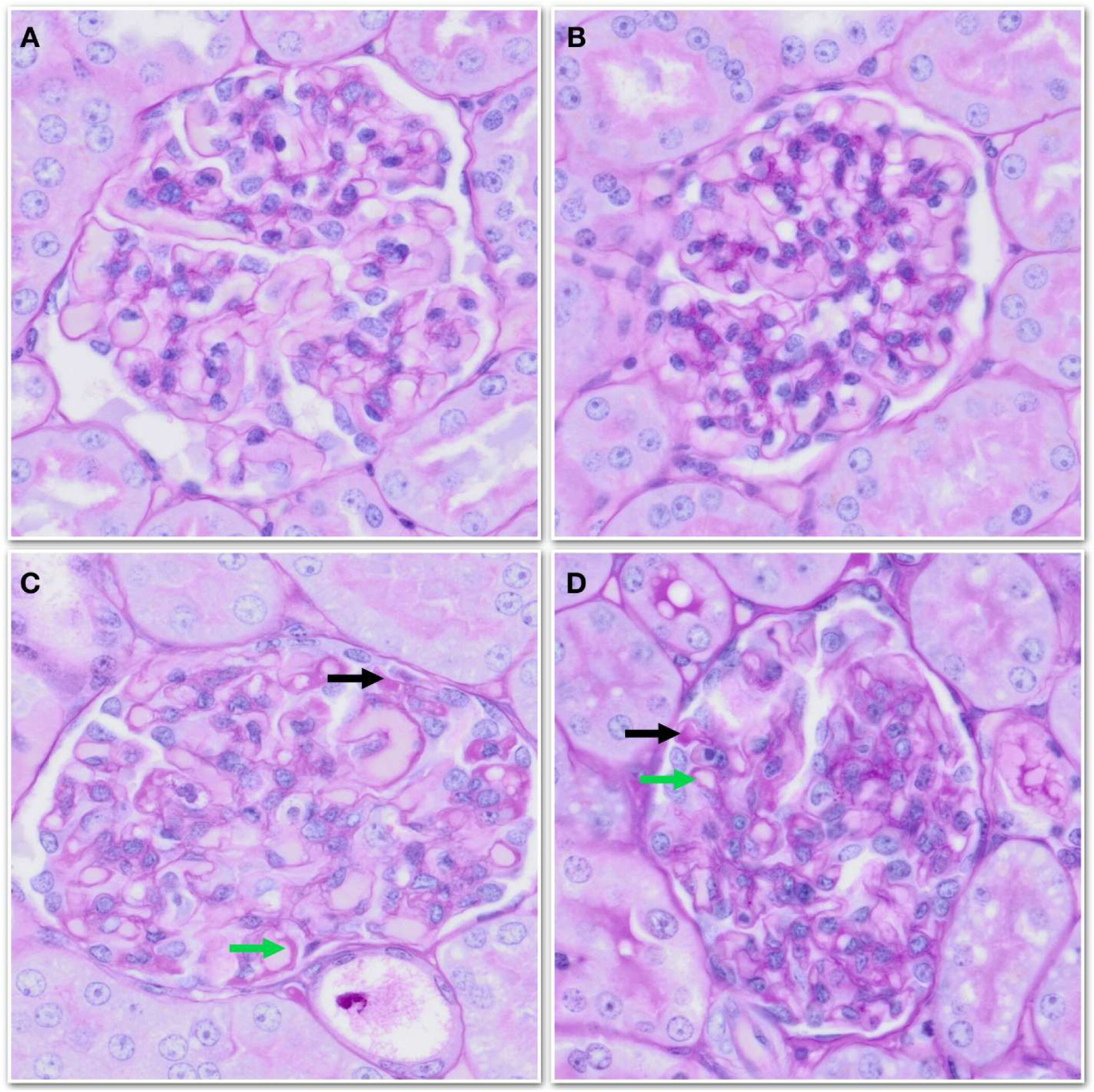
Review of PAS-stained slides by light microscopy reveals pathologic changes within the vasculature. Representative PAS-stained glomeruli from unexposed (A, B) and EBOV-exposed (C, D) ferrets at terminal timepoint. Black arrows show material consistent with fibrin. Green arrows show capillary wall thickening. All images are 140 × 140 µm.

In contrast, a substantial subset of glomeruli from EBOV-exposed ferrets showed reduced capillary loop patency, apparent capillary wall thickening, and increased PAS-positive material within capillary lumina (**Figure 1C-D**). In some capillary loops, PAS-positive material appeared to be associated with circumferential cuffing of material in the capillary walls (**Figure 1C-D**). Some capillary lumina also contained material morphologically consistent with fibrin.

### nnU-Net model segments and extracts glomeruli for further analysis

We hypothesized that DL models would identify additional subtle pathologic changes in the dataset. To enable this analysis, we first needed to extract glomeruli from whole-slide images. We trained an nnU-Net model to segment glomeruli from whole-slide images of PAS-stained kidney slides from EBOV-exposed and unexposed ferrets (**Figure 2**). Regions of interest were annotated from each slide and tiled into 25,238 image patches of 512 × 512 pixels for model training. The model was trained for 1,000 epochs.

**Figure 2:**
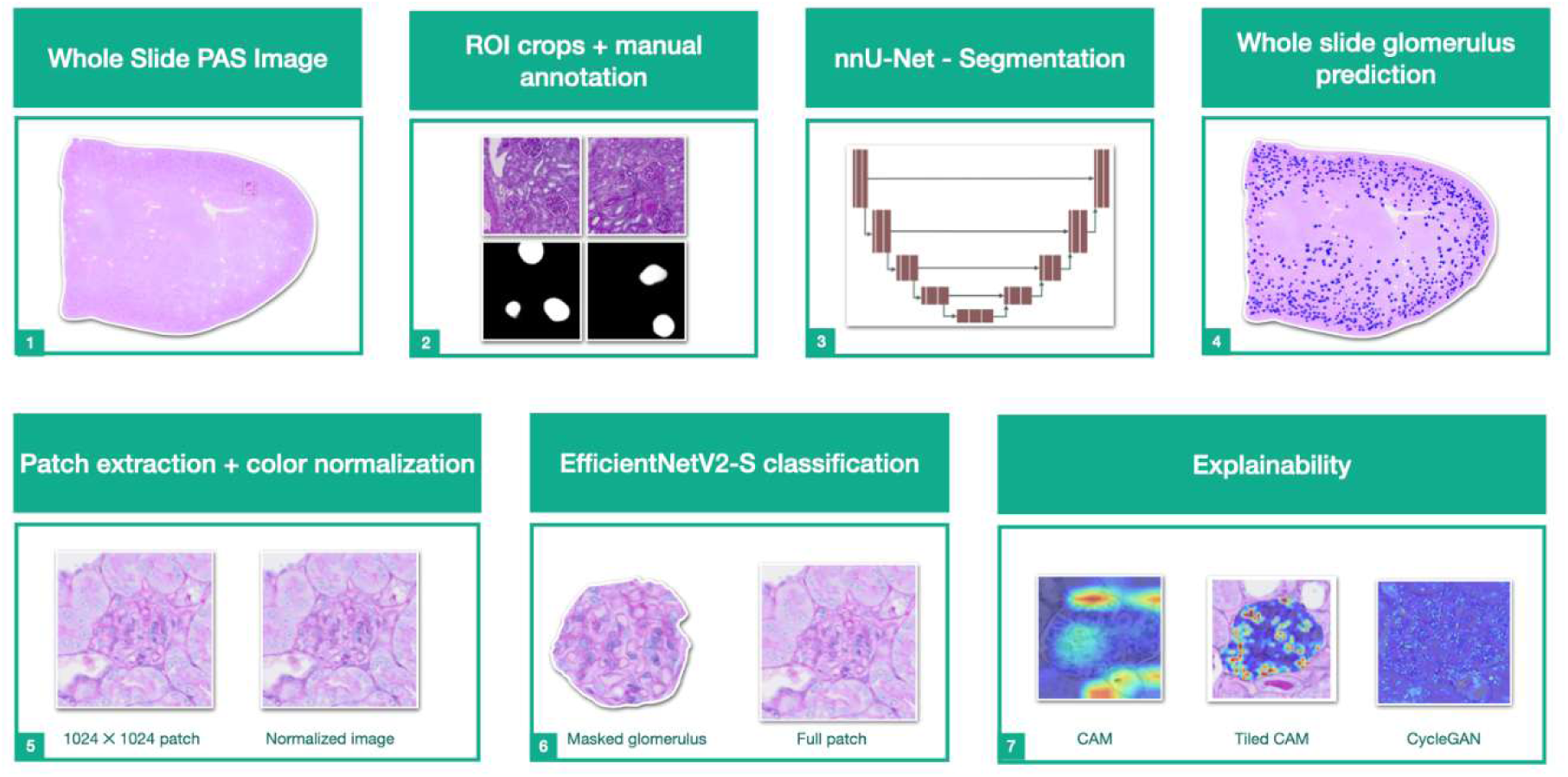
nnU-Net model segments and extracts glomeruli for downstream analysis. (1) Regions of interest (ROIs) were annotated for glomeruli on PAS-stained whole-slide images (WSIs) of ferret kidneys. (2) Regions of interest were extracted, and corresponding masks were created for glomeruli. (3) Images and masks were tiled into 512 × 512 pixel patches and nnU-Net training was performed. (4) The trained nnU-Net model was applied to whole-slide images to segment glomeruli. (5) 1024 x 1024 pixel regions (140.2µm × 140.2µm) were extracted from the center of each non-contiguous area predicted to be of the glomerulus class and color normalized to the same target image using the Macenko method. (6) Classifiers were trained to differentiate glomeruli from EBOV-exposed or unexposed ferrets using full images and masked images in which non-glomerular pixels were set to white. (7) HiResCAM, Mosaic-CAMs, and cycleGAN were used as discovery tools.

The trained model extracted 9,906 glomerular images. To assess extraction accuracy, 200 extracted images from all animals were randomly selected and reviewed by a pathologist; 183 contained glomeruli, corresponding to a positive predictive value of 91.5% (Wilson 95% confidence interval, 86.8%-94.6%). Pixel-level agreement with the manual annotations on the validation set was moderate (mean Dice score, 0.60). On qualitative review, true glomeruli were generally well delineated, and most discrepancies were small non-contiguous false-positive regions or minor differences in border placement relative to the annotations. Rarely, masks showed larger discrepancies, such as central holes, which did not affect the extracted images.

### Classifiers distinguish glomerular images from EBOV-exposed and unexposed ferrets

To evaluate whether extracted glomerular image regions could distinguish EBOV-exposed from unexposed ferrets, we trained a set of EfficientNetV2-S classifiers on the 9,906 extracted glomerular images (5-fold cross-validation with animal level hold-out test sets). Classification accuracy was high across cross-validation folds, ranging from 84% to 99% (**Supplemental Table 1**).

As most extracted image regions included tubules and interstitial tissue in addition to glomeruli, whether classification performance was partially driven by pathologic changes outside the glomerulus was unclear. To determine whether glomerular abnormality alone was sufficient for classification, we trained a second set of classifiers using glomerulus-only images in which all non-glomerular pixels were set to white. Classification accuracy remained high, ranging from 76% to 91% (**Supplemental Table 2**).

High classification accuracy following masking suggests that EBOV exposure-associated pathologic features were present within glomeruli. The slightly higher accuracy observed with full-image regions suggests that additional discriminative features may be unsurprisingly present in adjacent tubules and interstitial tissue.

### Traditional CAM-based methods lack sufficient spatial resolution to localize pathologic changes within glomeruli

To identify image regions most important for classification, we implemented HiResCAM for both full-image and glomerulus-only classifiers. Although HiResCAM highlighted regions contributing to model predictions, the resulting activation maps lacked sufficient spatial resolution necessary to localize specific pathologic features associated with EBOV exposure, both in the full-image classifier (**Figure 3A**) and in the glomerulus-only classifier (**Figure 3B**).

**Figure 3:**
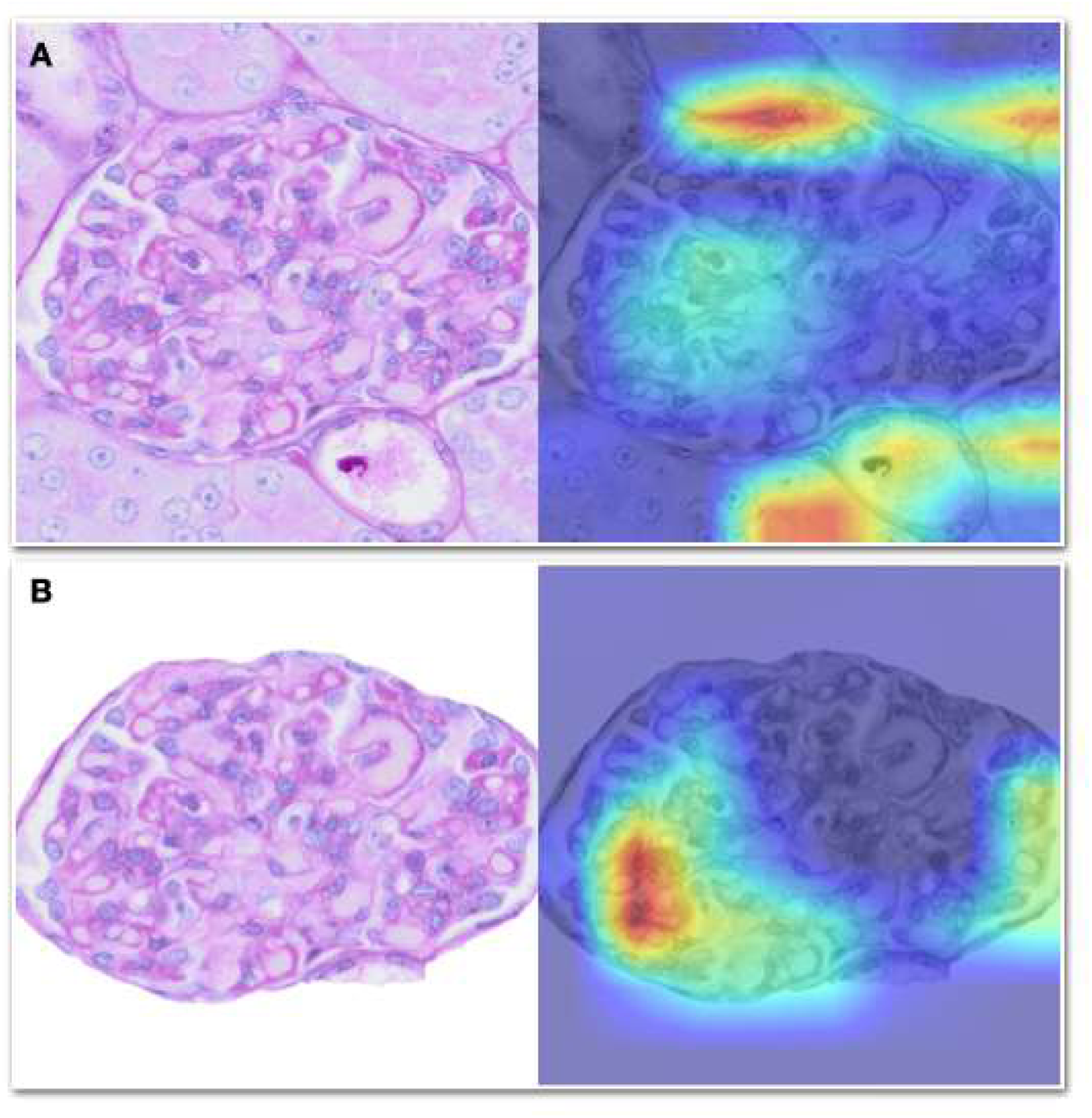
Traditional CAM-based methods lack sufficient resolution to localize pathologic changes within glomeruli of EBOV-exposed ferrets. HiResCAM class activation maps were generated from previously trained EfficientNetV2-S classifiers for a representative glomerulus from an EBOV-exposed ferret. (A) Full-image classifier: the original PAS-stained image, including surrounding tubules and interstitial tissue (left), and the HiResCAM overlay (right). (B) Glomerulus-only classifier: the same glomerulus with non-glomerular pixels masked to white (left), and the corresponding overlay (right). Warmer colors (yellow to red) indicate regions contributing more strongly to classification as EBOV-exposed; cooler colors (blue) indicate little contribution. The activation maps are broad and coarse, highlighting large areas rather than specific structures. All images are 140 × 140 µm.

### MOSAIC-CAMs provide cellular-level resolution and localize pathologic changes within glomeruli

Since traditional CAM methods lacked sufficient spatial resolution to identify cellular-level pathologic features, we trained a classifier on 256 × 256 pixel tiles from glomerulus-only images of EBOV-exposed and unexposed ferrets. We then generated high-resolution CAMs by iteratively evaluating overlapping image patches and averaging pixel-level importance scores across the entire image (termed MOSAIC-CAM).

MOSAIC-CAM localized discriminative features present within the glomerulus with high resolution. Activation maps frequently highlighted specific glomerular structures, including capillary loops and mesangial regions. Highlighted regions included areas of increased PAS-staining within capillaries, areas of sparse mesangial matrix, and individual podocytes, including enlarged cells with prominent nuclei in some glomeruli. (**Figure 4**).

**Figure 4:**
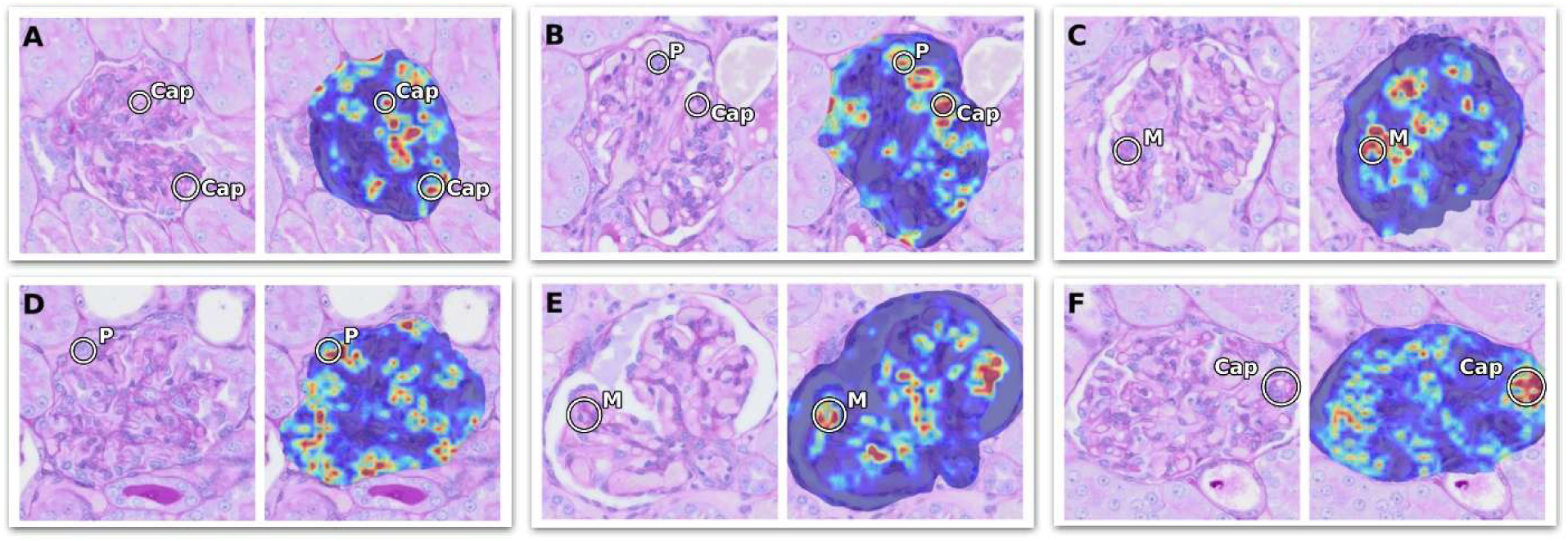
MOSAIC-CAMs provide cellular-level resolution and localize pathologic features within glomeruli. Multi-overlap spatial aggregation of interpretability class activation maps (MOSAIC-CAM) were generated using a tiled EfficientNetV2-S classifier trained to distinguish glomeruli from EBOV-exposed and unexposed ferrets. Glomeruli are from EBOV-exposed ferrets. Dark blue represents the masked area for glomerulus. Green to red represent mild to highly discriminative features. The MOSAIC-CAM method localized discriminative features to specific glomerular structures, including capillary loops, mesangial regions, and podocytes. Activation maps frequently highlighted areas of increased PAS-staining within capillaries and regions of sparse mesangial matrix. All images are 140 x 140 microns in size. Cap = capillary, P=podocyte, M=mesangial region.

### CycleGAN highlights morphologic features associated with EBOV exposure in glomeruli

Tiled iterative CAMs identified where discriminative features were located within EBOV-exposed glomeruli but did not directly indicate how these regions differed morphologically from unexposed glomeruli. We therefore evaluated whether CycleGAN, a generative transform approach that modifies image characteristics (e.g color, texture) to resemble a target image set, could help identify morphologic features associated with EBOV exposure.

After training on images from EBOV-exposed and unexposed glomeruli, the CycleGAN model was applied to EBOV-exposed glomeruli images (**Figure 5A**) to generate transformed images resembling the unexposed group (**Figure 5B**). Heatmaps were then generated to visualize regions altered during image translation (**Figure 5C**).

**Figure 5:**
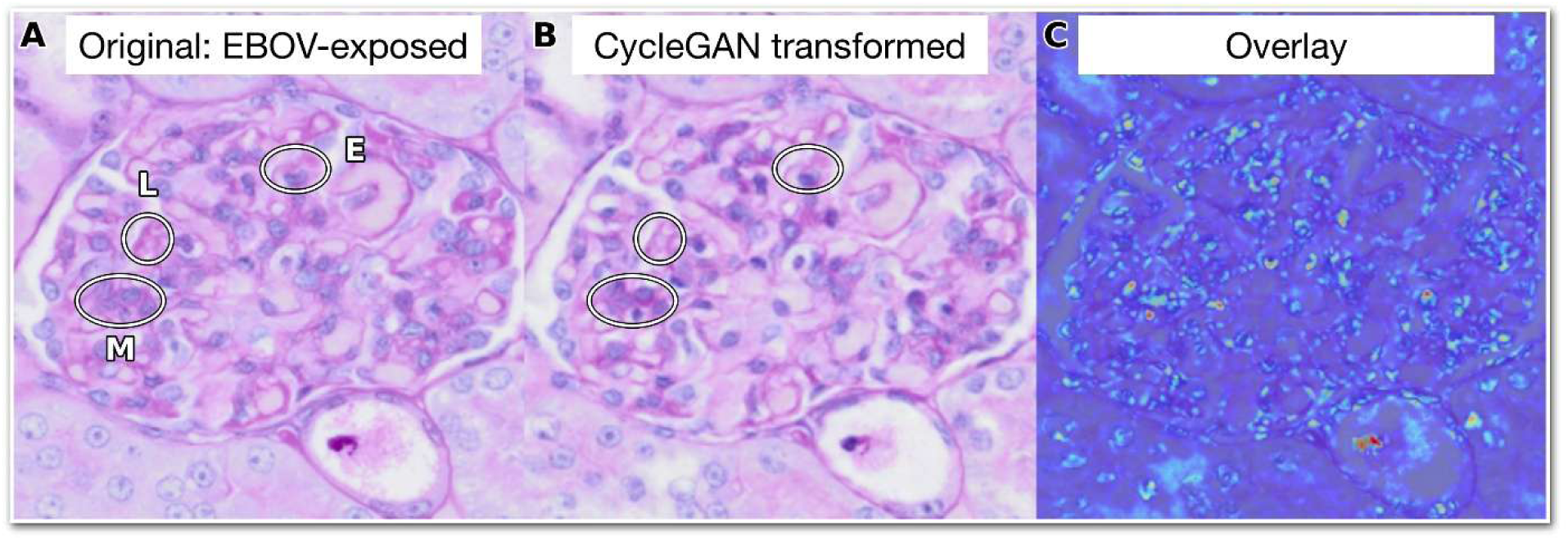
Cycle-consistent generative adversarial network (CycleGAN) highlights morphologic changes associated with Ebola virus (EBOV) exposure in glomeruli. Representative images demonstrate the use of CycleGAN to visualize how EBOV-associated glomerular features differ from unexposed glomeruli. An original image of a glomerulus from an EBOV-exposed ferret (A) was transformed by CycleGAN to resemble the unexposed class (B). Circles mark corresponding regions in (A) and (B): M = mesangium, E = endothelial nuclei, L = capillary lumen. A heatmap shows the location of color differences between images (C): blue indicates little or no change, and green to red indicate increasing difference.

As shown in Figure 5, several features were highlighted by CycleGAN transformation, including reduction of the prominence of fibrin-like material, increased mesangial matrix in areas where it was sparse, and attenuated PAS staining within capillary walls. The model also consistently darkened nuclei in images translated from the EBOV-exposed to the unexposed class. The identification of PAS staining within capillaries was consistent with the tiled CAM results.

Although several features highlighted by CycleGAN had been noted during conventional histopathologic evaluation, differences in nuclear coloration and mesangial staining were only noted after the CAM and CycleGAN assessments. Together, these findings suggest that tiled iterative CAMs and CycleGAN approaches provide complementary information to identify subtle morphologic changes associated with EBOV exposure. CAMs identify where discriminative features are located within glomeruli, whereas CycleGAN helps visualize how identified regions differ morphologically between EBOV-exposed and unexposed glomeruli.

### Ultrastructural analysis confirms pathologic changes observed on PAS-stained light microscopy

Electron microscopy revealed widespread endothelial damage throughout glomeruli from EBOV-exposed ferrets, including cellular swelling, loss of fenestrae, detachment from the basement membrane, nuclear clearing, and cell death (**Figure 6A,B**). Fibrin and virus particles were present within the capillary lumens, and multifocal effacement of podocyte foot processes was observed (**Figure 6B**). Mesangial cell degeneration and death were present, along with dissolution of mesangial matrix consistent with mesangiolysis. Mature virus particles were present within mesangial regions (**Figure 6C**). Reactive and degenerative changes were present throughout the podocytes (**Figure 6D**). Electron microscopy largely validated the findings of both conventional light microscopy evaluation and DL-assisted microscopic analysis (**Figure 7**). Additionally ultrastructural analysis revealed multiple pathologic changes that were not visible by light microscopy including multi-focal foot process effacement, mesangial cell rupture, and viral particles within the capillaries and the mesangium.

**Figure 6:**
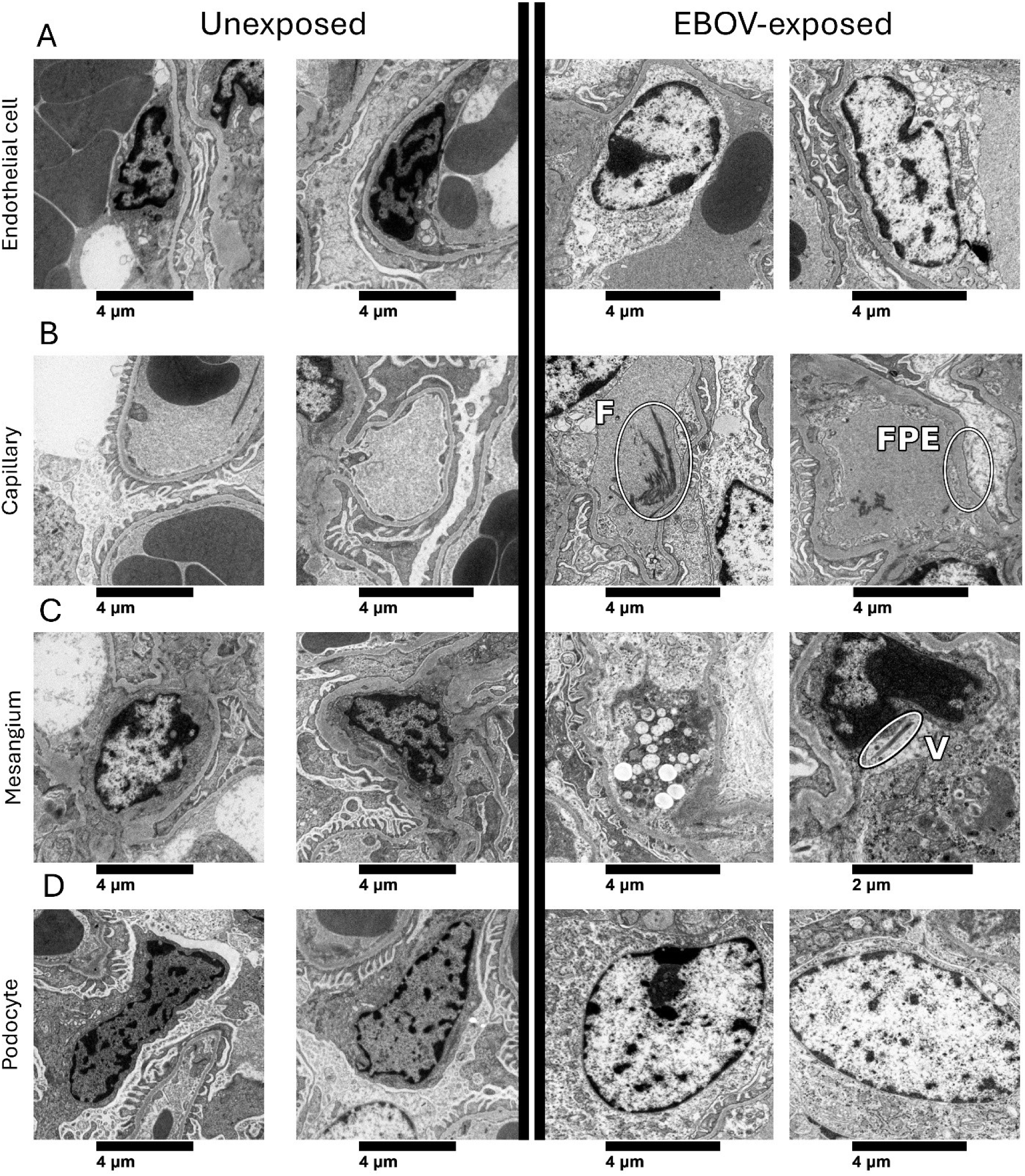
Ultrastructural analysis confirms pathologic changes seen on PAS-stained light microscopy. Representative transmission electron micrographs of glomeruli from unexposed (left two columns) and EBOV-exposed (right two columns) ferrets. (A) Endothelial cells. Endothelial cells from EBOV-exposed animals are swollen and have enlarged, cleared nuclei. (B) Capillaries. Fibrin (F) is present within the capillary lumen of an EBOV-exposed animal, and foot process effacement (FPE) is evident along the capillary wall. (C) Mesangium. Mesangial cells from EBOV-exposed animals show degeneration, vacuolation, and loss of the surrounding matrix. Virus particles (V) are present in the mesangial region adjacent to the nucleus. (D) Podocytes. Podocytes from EBOV-exposed animals show reactive and degenerative changes, including nuclear swelling and clearing. Scale bars are as shown in each image.

**Figure 7:**
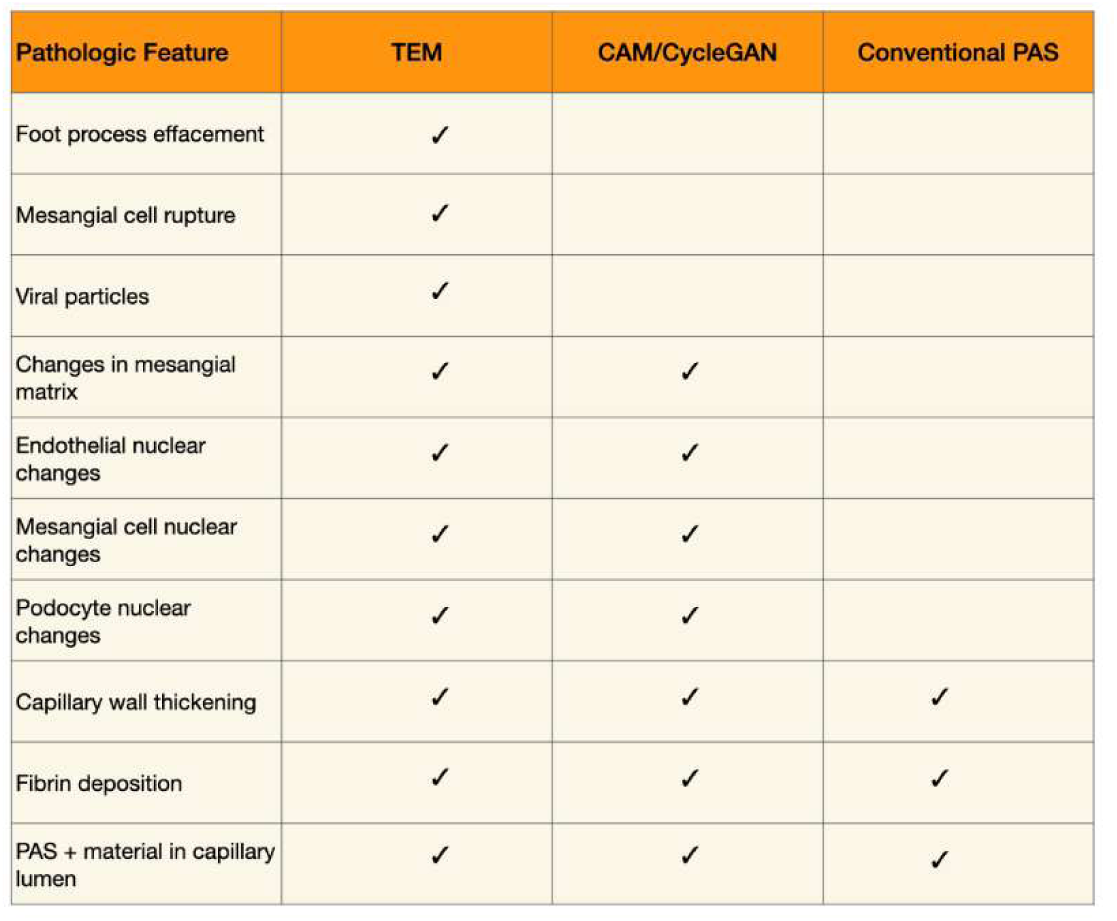
Cycle-consistent generative adversarial network (CycleGAN) and class activation map (CAM) approaches highlighted multiple pathologic findings that were also present on transmission electron microscopy but missed by conventional evaluation of PAS staining.

## Discussion

AKI is a common component of MODS in severe EVD and is notably independently associated with case fatality[1]. AKI as a clinical syndrome encompasses different underlying renal pathologies, including of the glomerular, tubulointerstitial and vascular components of the renal architecture. Acute tubular injury (ATI), formerly called acute tubular necrosis, without inflammation is the most commonly reported pathologic abnormality in animal models of EVD [25] as well as the most common form of AKI overall. ATI in EVD likely reflects multifactorial insults, including ischemia (profound intravascular volume depletion related to hypovolemia and/or hemorrhage, viral sepsis, endothelial injury, thrombosis) and direct tubular toxicity (myoglobin secondary to rhabdomyolysis, hyperbilirubinemia) [6 26 27].

Consistent with this predominance of ATI, tubules exhibited the most overt pathology on light microscopy in the EBOV-exposed ferrets. However, no infected tubular epithelial cells were identified by electron microscopy, and extraglomerular viral particles were found predominantly within the interstitial space, including the peritubular capillaries. These findings suggest that direct viral infection of tubules was unlikely to be the primary cause of tubular injury. This is consistent with what has been seen in other models. For instance, in an NHP model, the reported rarity of viral particles within the tubule by TEM was considered insufficient to attribute the tubular pathology to direct viral replication [28]. Ischemic and/or toxic mechanisms likely contributed to tubular injury in these ferrets. While proteinaceous and mineral casts were noted within tubules, characteristic myoglobin or bilirubin casts were not observed.

Although tubular injury was the most conspicuous renal lesion by light microscopy, a detailed examination revealed pathologic changes within the glomeruli. Glomerular capillary walls were thickened and contained increased PAS-positive material, consistent with findings previously reported in EBOV-exposed ferrets [12]. Ultrastructurally, this appeared to correspond to endothelial cell degeneration and necrosis, with loss of fenestration and detachment from the basement membrane, along with fibrin detection in the capillaries. In addition to the expected findings, DL-aided analysis of the PAS-stained slides by light microscopy suggested a loss of mesangial matrix, along with nuclear swelling and clearing in multiple cell types, including podocytes, endothelial cells, and mesangial cells. TEM analysis confirmed these findings, and also showed podocyte damage with focal foot process effacement and ruptured cells along with mature viral particles in the mesangium. Mesangial cells are mesenchymal derived cells that regulate filtration, contribute to matrix homeostasis, and engage in phagocytosis [29]. The number of glomerular capillaries that showed degenerative/necrotic changes, was greater than suggested by the presence of virus alone, suggesting pathophysiologic mechanisms other than direct viral infection also contributed. Both TNFα and EBOV glycoprotein are known to increase permeability of the endothelium, induce intercellular gaps, and cause loss of adhesion to basement membrane, and potentially trigger apoptosis[30 31]. The degenerative changes and death of podocytes, along with focal foot process effacement, on the other hand, could have been secondary to ischemic changes[32].

Detailing these pathologic changes represents a step toward a more comprehensive understanding of EVD. However, placing these findings in the context of human disease is challenging because descriptions of human glomerular pathology are limited. Established NHP models therefore provide an important experimental reference for interpreting the ferret findings. Overall, the glomerular changes observed in these ferrets overlap with those reported in NHP models, including endothelial injury, fibrin deposition, podocyte damage, and ischemic changes [9 10 28]. In the tubular and interstitial spaces, both ferrets and monkeys develop prominent ATI [7 12]. In addition, there was acute interstitial nephritis present in the EBOV-exposed ferrets, consistent with the interstitial nephritis previously described in SUDV-exposed ferrets[33].

There are several limitations to this study. First, the number of biologic replicates was small (5 EBOV-exposed and 7 unexposed ferrets) and sampled at a single terminal timepoint. Second, glomerular segmentation and extraction were imperfect. Third, classifier accuracy varied across the animal-level cross-validation folds, which may suggest heterogeneity among the few animals available. Fourth, the classifiers distinguish exposure status, so highlighted features are candidates and not proof of pathogenic significance. Finally, CycleGAN translation is qualitative and can introduce artifactual changes. Even so, combining CAM and CycleGAN highlighted subtle changes on light microscopy in a small dataset, and we expect this approach to yield more pathology-specific annotations when applied with larger datasets.

The use of computational approaches to help identify subtle pathologic features on histopathology images has practical and scientific value beyond the present findings. Because this approach requires only scanned slides, it makes responsible use of tissue that has already been collected and may reduce the need for additional animals. Features identified computationally can then be tested with targeted methods such as IHC, special stains, or EM. We anticipate that generative transformation combined with CAM approaches will help discover previously unrecognized, subtle pathologic changes in EVD and in other diseases in which injury is distributed and/or subtle.

In summary, deep learning-augmented review of histology slides from EBOV-exposed ferrets revealed widespread glomerular changes. The range of pathologic changes (endothelial degeneration with loss of fenestration, intraluminal fibrin, viral particles in the mesangium, and podocyte injury), together with their distribution across glomeruli, suggests that glomerular injury may contribute to the renal dysfunction seen in patients with EVD, which is closely tied to mortality.

## Disclaimer

This research was supported in part by the Intramural Research Program of the National Institutes of Health (NIH). This project has been funded in whole or in part with federal funds from the National Cancer Institute, National Institutes of Health, under Contract No. 75N91019D00024. The content of this publication does not necessarily reflect the views or policies of the Department of Health and Human Services, nor does mention of trade names, commercial products, or organizations imply endorsement by the U.S. Government. The contributions of the NIH author(s) are considered Works of the United States Government. The findings and conclusions presented in this paper are those of the author(s) and do not necessarily reflect the views of the NIH or the U.S. Department of Health and Human Services. The authors report no conflicts of interest.

## Supplemental

**Supplemental Table 1:**
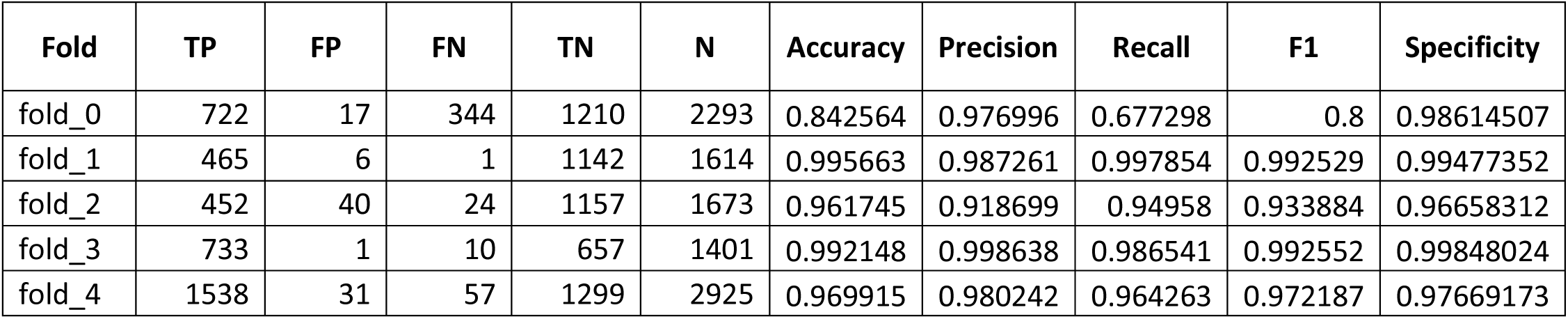
Classifier is able to separate glomerular images with tubules from EBOV-exposed and unexposed ferrets.

**Supplemental Table 2:** A classifier is able to separate masked glomeruli from EBOV-exposed and unexposed ferrets.

| **Fold** | **TP** | **FP** | **FN** | **TN** | **N** | **Accuracy** | **Precision** | **Recall** | **F1** | **Specificity** |
|---|---|---|---|---|---|---|---|---|---|---|
| fold_0 | 731 | 219 | 335 | 1008 | 2293 | 0.758395 | 0.769474 | 0.685741 | 0.725198 | 0.82151589 |
| fold_1 | 456 | 152 | 10 | 996 | 1614 | 0.899628 | 0.75 | 0.978541 | 0.849162 | 0.86759582 |
| fold_2 | 409 | 324 | 67 | 873 | 1673 | 0.766288 | 0.557981 | 0.859244 | 0.676592 | 0.72932331 |
| fold_3 | 692 | 78 | 51 | 580 | 1401 | 0.907923 | 0.898701 | 0.931359 | 0.914739 | 0.88145897 |
| fold_4 | 1195 | 40 | 400 | 1290 | 2925 | 0.849573 | 0.967611 | 0.749216 | 0.844523 | 0.96992481 |

## References

1. Hunt L, Gupta-Wright A, Simms V, et al. Clinical presentation, biochemical, and haematological parameters and their association with outcome in patients with Ebola virus disease: an observational cohort study. The Lancet Infectious Diseases 2015;15(11):1292–99 doi: 10.1016/S1473-3099(15)00144-9.

2. Lanini S, Portella G, Vairo F, et al. Relationship between viremia and specific organ damage in Ebola patients: a cohort study. Clinical Infectious Diseases 2018;66(1):36–44 doi: 10.1093/cid/cix704.

3. Mulangu S, Dodd LE, Davey RT, Jr., et al. A randomized, controlled trial of Ebola virus disease therapeutics. New England Journal of Medicine 2019;381(24):2293–303 doi: 10.1056/NEJMoa1910993.

4. Jacob ST, Crozier I, Fischer WA, 2nd, et al. Ebola virus disease. Nat Rev Dis Primers 2020;6(1):13 doi: 10.1038/s41572-020-0147-3 [published Online First: 20200220].

5. Baseler L, Chertow DS, Johnson KM, Feldmann H, Morens DM. The Pathogenesis of Ebola Virus Disease. Annual Review of Pathology: Mechanisms of Disease 2017;12:387–418 doi: 10.1146/annurev-pathol-052016-100506.

6. Kasereka MC, Mukadi-Bamuleka D, Kitenge-Omasumbu R, et al. Rhabdomyolysis, Acute Kidney Injury, and Mortality in Ebola Virus Disease: Retrospective Analysis of Cases From the Eastern Democratic Republic of the Congo, 2019. J Infect Dis 2024;230(2):e465–e73 doi: 10.1093/infdis/jiae224.

7. Warren T, Zumbrun E, Weidner JM, et al. Characterization of Ebola Virus Disease (EVD) in Rhesus Monkeys for Development of EVD Therapeutics. Viruses 2020; 12(1).

8. Mani V, Chu WT, Yang HJ, et al. Reactive oxygen species-related oxidative changes are associated with splenic lymphocyte depletion in Ebola virus infection. npj Imaging 2025;3:16 doi: 10.1038/s44303-025-00079-x.

9. Ryabchikova EI, Price BBS. Ebola and Marburg Viruses: A View of Infection Using Electron Microscopy. Columbus, OH: Battelle Press, 2004.

10. Carrion R, Ro Y, Hoosien K, et al. A small nonhuman primate model for filovirus-induced disease. Virology 2011;420(2):117–24 doi: 10.1016/j.virol.2011.08.022.

11. Cross RW, Mire CE, Borisevich V, Geisbert JB, Fenton KA, Geisbert TW. The domestic ferret (Mustela putorius furo) as a lethal infection model for 3 species of ebolavirus. The Journal of Infectious Diseases 2016;214(4):565–69 doi: 10.1093/infdis/jiw209.

12. Kozak R, He S, Kroeker A, et al. Ferrets infected with Bundibugyo virus or Ebola virus recapitulate important aspects of human filovirus disease. Journal of Virology 2016;90(20):9209–23 doi: 10.1128/JVI.01033-16.

13. Kather JN, Pearson AT, Halama N, et al. Deep learning can predict microsatellite instability directly from histology in gastrointestinal cancer. Nat Med 2019;25(7):1054–56 doi: 10.1038/s41591-019-0462-y [published Online First: 20190603].

14. Poplin R, Varadarajan AV, Blumer K, et al. Prediction of cardiovascular risk factors from retinal fundus photographs via deep learning. Nat Biomed Eng 2018;2(3):158–64 doi: 10.1038/s41551-018-0195-0 [published Online First: 20180219].

15. Lamprou V, Kallipolitis A, Maglogiannis I. On the evaluation of deep learning interpretability methods for medical images under the scope of faithfulness. Computer Methods and Programs in Biomedicine 2024;253:108238 doi: 10.1016/j.cmpb.2024.108238.

16. Learning deep features for discriminative localization. Proceedings of the IEEE conference on computer vision and pattern recognition; 2016.

17. Draelos RL, Carin L. Use HiResCAM instead of Grad-CAM for faithful explanations of convolutional neural networks. arXiv preprint arXiv:2011.08891 2020.

18. Lee J, Nishikawa RM. Improving lesion detection in mammograms by leveraging a Cycle-GAN-based lesion remover. Breast Cancer Research 2024;26(1):21 doi: 10.1186/s13058-024-01777-x.

19. Korkinof D, Rijken T, O’Neill M, Yearsley J, Harvey H, Glocker B. High-resolution mammogram synthesis using progressive generative adversarial networks. arXiv preprint arXiv:1807.03401 2018.

20. Unpaired image-to-image translation using cycle-consistent adversarial networks. Proceedings of the IEEE international conference on computer vision; 2017.

21. Isensee F, Jaeger PF, Kohl SAA, Petersen J, Maier-Hein KH. nnU-Net: a self-configuring method for deep learning-based biomedical image segmentation. Nature Methods 2021;18(2):203–11 doi: 10.1038/s41592-020-01008-z.

22. Liu Y, Chu WT, Gilani SQ, et al. Machine learning-enabled quantification of hepatocellular necrosis in the liver after lethal Marburg and Ebola virus exposures. J Infect Dis 2026 doi: 10.1093/infdis/jiag040 [published Online First: 20260122].

23. A method for normalizing histology slides for quantitative analysis. 2009 IEEE International Symposium on Biomedical Imaging: From Nano to Macro; 2009.

24. PyTorch: an imperative style, high-performance deep learning library. Advances in Neural Information Processing Systems 32 (NeurIPS 2019); 2019.

25. Martines RB, Ng DL, Greer PW, Rollin PE, Zaki SR. Tissue and cellular tropism, pathology and pathogenesis of Ebola and Marburg viruses. J Pathol 2015;235(2):153–74 doi: 10.1002/path.4456.

26. Lee Ji H, Calcagno C, Feuerstein Irwin M, et al. Magnetic Resonance Imaging for Monitoring of Hepatic Disease Induced by Ebola Virus: a Nonhuman Primate Proof-of-Concept Study. Microbiology Spectrum 2023;11(3):e03538–22 doi: 10.1128/spectrum.03538-22.

27. Blair PW, Kortepeter MG, Downey LG, et al. Intensive Care Unit-Like Care of Nonhuman Primates with Ebola Virus Disease. J Infect Dis 2021;224(4):632–42 doi: 10.1093/infdis/jiaa781.

28. Baskerville A, Fisher-Hoch SP, Neild GH, Dowsett AB. Ultrastructural pathology of experimental Ebola haemorrhagic fever virus infection. The Journal of Pathology 1985;147(3):199–209 doi: 10.1002/path.1711470308.

29. Abboud HE. Mesangial cell biology. Exp Cell Res 2012;318(9):979–85 doi: 10.1016/j.yexcr.2012.02.025 [published Online First: 20120305].

30. Wahl-Jensen VM, Afanasieva TA, Seebach J, Ströher U, Feldmann H, Schnittler HJ. Effects of Ebola virus glycoproteins on endothelial cell activation and barrier function. J Virol 2005;79(16):10442–50 doi: 10.1128/jvi.79.16.10442-10450.2005.

31. Ray RB, Basu A, Steele R, et al. Ebola virus glycoprotein-mediated anoikis of primary human cardiac microvascular endothelial cells. Virology 2004;321(2):181–88 doi: 10.1016/j.virol.2003.12.014.

32. Wagner MC, Rhodes G, Wang E, et al. Ischemic injury to kidney induces glomerular podocyte effacement and dissociation of slit diaphragm proteins Neph1 and ZO-1. J Biol Chem 2008;283(51):35579–89 doi: 10.1074/jbc.M805507200 [published Online First: 20081014].

33. Kroeker A, He S, de La Vega MA, Wong G, Embury-Hyatt C, Qiu X. Characterization of Sudan Ebolavirus infection in ferrets. Oncotarget 2017;8(28):46262–72 doi: 10.18632/oncotarget.17694.

